# Evaluation of AI for the detection of *Cyclospora* in trichrome-stained stool specimens

**DOI:** 10.64898/2026.12.22.776287

**Authors:** Riley A McFarlane, Marian Acurio, Michael Henderson, EmmyLou De la Cruz, Dylan Brown, Bria Harris, Rebecca Gobin, Erin McElvania

## Abstract

Clinical microbiology laboratories across the United States encounter annual *Cyclospora cayetanensis* outbreaks, with the 2026 cyclosporiasis season yielding an unprecedented number of cases. Reported cases increased more than 16-fold compared with 2025, with 49 states and the District of Columbia reporting infections. Manual microscopy is the gold standard for identifying intestinal parasites, but is technically challenging and time-consuming, contributing to fatigue and potential interpretive errors. Furthermore, modified acid-fast staining or autofluorescence is required to confirm *Cyclospora* infection, as routine trichrome staining is insufficient for reliable identification. Artificial intelligence (AI)-assisted ova and parasite identification has demonstrated potential for alleviating the microscopy workload. However, its performance in detecting *Cyclospora* on trichrome-stained slides has not been investigated. This study evaluated Techcyte AI as a screening aid for *Cyclospora* in trichrome-stained stool specimens by comparing AI-assisted classifications with standard-of-care (SOC) results. Among 595 specimens, 31 were positive for *Cyclospora* by SOC, whereas Techcyte AI classified 70 as potentially positive and requiring manual review, capturing all but one SOC-positive specimens. Overall, AI demonstrated 96.8% positive agreement and 92.9% negative agreement with SOC. The retrospective nature of this study limited discrepant testing, however, expert review suggests five AI-identified positive specimens that were SOC-negative. These findings demonstrate the utility of AI for detecting *Cyclospora* in trichrome-stained specimens, a preparation not routinely used for this purpose. Integrating AI into laboratory workflows may prioritize specimens for confirmatory testing and streamline negative screening, thereby reducing review time and unnecessary additional staining. Nonetheless, scientist review remains essential to evaluate AI-flagged specimens.

**Importance:** Manual microscopic examination for ova and parasites presents several challenges, which are amplified during *Cyclospora* outbreaks. Scientists devote considerable time examining negative slides, as well as performing additional microscopy procedures to confirm the presence of *Cyclospora* oocysts. Artificial intelligence (AI)-assisted screening of stool specimens has emerged as a promising approach to improve laboratory workflow efficiency; however, its utility for identifying *Cyclospora* in trichrome-stained preparations has not been evaluated. This study investigated the performance of Techcyte AI for this particular challenge. The findings demonstrate the utility of Techcyte AI as a screening tool to highlight areas of interest on trichrome-stained slides while deprioritizing specimens less likely to contain relevant findings. Although scientist oversight remains necessary for confirmation and final interpretation, AI-assisted screening of routinely-prepared slides may reduce slide review time and limit unnecessary use of additional microscopy procedures.

## Main text

Outbreaks of *Cyclospora cayetanensis* infection in the United States (US) have been documented nearly annually since the mid-1990s (1). Typically occurring in the spring or summer, outbreaks are most commonly associated with the consumption of fresh produce, including raspberries, basil, lettuce, and cilantro, contaminated with human feces containing parasitic oocysts (2). In 2026, the year of this study, 21,642 US-acquired cyclosporiasis cases were reported between May 1-August 31 (as of December 8, 2026) (3). This represents a substantial increase compared to the same period in 2025, during which 1,180 cases were reported. The unprecedented case burden and corresponding increase in laboratory specimen volume resulted in delays in ova and parasite (O&P) testing and highlighted workflow challenges, particularly in *Cyclospora* identification.

Manual microscopy remains the gold standard for intestinal parasite identification (4). Routine O&P examination involves microscopic evaluation of stool concentrates using wet mount and trichrome-stained preparations. However, this labor-intensive process requires considerable technical expertise and yields discouragingly low specimen positivity rates in the US (5). These factors may contribute to eye fatigue, burnout, and interpretive errors, which are potentially exacerbated during outbreaks.

*Cyclospora* identification introduces additional workflow complexities, as confirmatory microscopy is often necessary beyond routine O&P examination. Oocysts typically remain unstained in trichrome preparations and may therefore go undetected. Consequently, specialized staining, such as modified acid-fast or safranin staining, are often used to confirm *Cyclospora* infection. Although oocysts can be visualized in wet mounts, performing additional examination using ultraviolet fluorescence microscopy may provide more reliable detection (6). Diagnostic practices vary among laboratories, with confirmatory microscopy sometimes performed only upon physician request or through separate test orders. These practices may contribute to missed diagnoses when clinicians do not suspect *Cyclospora*, while laboratory scientist-initiated confirmatory testing may result in unnecessary staining of negative specimens. These limitations highlight the need for more efficient and reliable approaches to *Cyclospora* identification within routine O&P workflows.

One promising approach to improving O&P examination is the implementation of artificial intelligence (AI) detection platforms. Through a collaboration between Techcyte (Techcyte Inc., Orem, Utah) and ARUP Laboratories, an AI-augmented O&P detection tool was developed to analyze wet mount, trichrome, and modified acid-fast preparations. Using a convolutional neural network, the software classifies parasitic structures in digitized slide images for scientist review. Studies have demonstrated that AI-assisted parasite identification achieves analytical sensitivity and specificity comparable or superior to standard of care (SOC) (5, 7-10), potentially improving result turnaround times and laboratory scientist satisfaction. Although AI-assisted detection of *Cyclospora* in wet mounts has been demonstrated, its performance with *Cyclospora* identification in trichrome-stained specimens remains unexplored. The objective of this study was to evaluate the utility of Techcyte AI for detecting *Cyclospora* in trichrome-stained stool specimens, a time-consuming and challenging process even for experienced scientists.

To compare the performance of Techcyte AI with the SOC method for *Cyclospora* detection, 595 stool specimens collected between July 7 and July 28, 2026, during the Illinois *Cyclospora* outbreak were retrospectively analyzed. Wet mount and trichrome-stained slides were prepared for each sample. Trichrome slides were digitized using a Promana scanner, which captured 81.3 mm^2^ per slide. Techcyte AI analyzed the images and assigned organism classifications to detected morphologies. Scientists reviewed the AI-identified objects and classified each as negative or potentially positive for *Cyclospora*, while blinded to SOC interpretations. In parallel, SOC testing began with bright-field wet mount examination, then modified acid-fast staining was performed for confirmation when *Cyclospora* was suspected. Specimens not selected for confirmatory staining based on the wet mount were classified as negative. These SOC interpretations served as the reference standard, and SOC readers were blinded to the AI-assisted interpretations. Representative images of *Cyclospora* oocysts in the various preparations examined in this study are shown in Figure 1.

**Figure 1.**
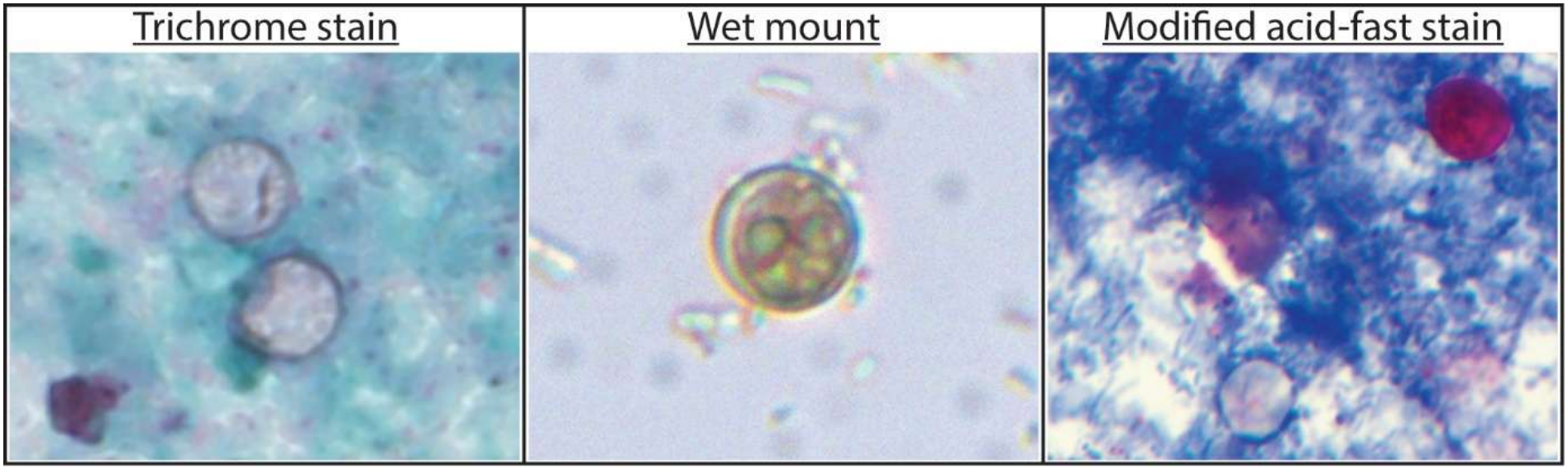
*Cyclospora* oocysts in various microscopy preparations. The trichrome-stained specimen was imaged using a Promana scanner. Wet mount and modified acid-fast-stained preparations were imaged using a manual microscope. Each image represents an independent specimen.

Of the 595 samples analyzed, AI assisted in the classification of 525 negative specimens and 70 as potentially positive for *Cyclospora*, with manual evaluation required for confirmation (Table 1). Within the same set of specimens, SOC classified 564 samples as negative and 31 as positive (Table 1). Overall, AI and SOC were discordant for 41 samples. Of these, 40 were classified as potentially positive by AI but negative by SOC, indicating a tendency toward positive classifications by the AI-assisted method relative to SOC. AI correctly classified 30 of the 31 SOC-positive specimens, with one specimen incorrectly classified as negative. Together this data corresponds to a positive percent agreement of 96.8% (95% CI, 83.8% to 99.4%) and a negative percent agreement of 92.9% (95% CI, 90.5% to 94.7%) between AI and SOC. Although positive discordance was infrequent, it demonstrates that AI-assisted detection of *Cyclospora* in trichrome-stained specimens is not infallible, with SOC identifying one additional positive specimen in this cohort.

**Table 1.** Comparison of AI-assisted and standard-of-care interpretations for the detection of *Cyclospora* in 595 trichrome-stained stool specimens. PPA= positive percent agreement. NPA= negative percent agreement. CI= confidence interval. 95% confidence intervals for positive and negative percent agreement were calculated using the Wilson score method without continuity correction (prop.test in R, version 4.3.3).

|  | Standard of care<br>(manual microscopy) |  |  |  | PPA<br>(95% CI) | NPA<br>(95% CI) |
|---|---|---|---|---|---|---|
| AI-assisted review |  | Positive | Negative | Total | 96.8%<br>(83.8% to 99.4%) | 92.9%<br>(90.5% to 94.7%) |
|  | Positive | 30 | 40 | 70 |  |  |
|  | Negative | 1 | 524 | 525 |  |  |
|  | Total | 31 | 564 | 595 |  |  |

Among the 40 SOC-negative/AI-positive specimens, many remained suggestive of *Cyclospora* upon rereview of the Techcyte images. Because confirmatory modified acid-fast-stained slides and corresponding stool specimens were unavailable, scientists manually reviewed the trichrome-stained slides to determine the likelihood of *Cyclospora* positivity. Although *Cyclospora* cannot be definitively identified retrospectively using trichrome staining, five specimens were classified as having a high likelihood of containing *Cyclospora*. These findings suggest that AI likely detected *Cyclospora* missed by SOC. Notably, Techcyte AI detected 21–108 potential *Cyclospora* morphologies in each of these five specimens, compared with 1–13 in each of the remaining 35 specimens. Therefore, establishing a threshold number of detected morphologies to trigger manual review of SOC-negative/AI-positive specimens may help minimize missed positives.

One possible explanation for the false-negative result obtained with Techcyte AI is a low organism burden. To investigate this possibility, the original trichrome-stained slide was rescanned, and two additional slides each were prepared from the saved stool concentrate using trichrome and modified acid-fast staining. AI flagged areas of interest for *Cyclospora* on both the rescanned original and newly prepared trichrome-stained slides. Laboratory scientists identified *Cyclospora* on one of the two modified acid-fast-stained slides. These observations may indicate that the stool specimen contained a low number of *Cyclospora* oocysts, as detection was inconsistent across both AI-assisted analysis and manual microscopic examination.

The findings of this study support Techcyte AI as a valuable screening tool for rapidly assessing specimens on trichrome-stained slides. AI-assisted screening quickly and accurately classified 524 specimens as negative for *Cyclospora*. This demonstrates the potential to expedite the interpretation and reporting of negative results by applying AI analysis to trichrome-stained slides routinely prepared as part of O&P examinations. Additionally, AI flagged suspicious morphologies in 70 specimens, which would provide scientists with a targeted subset of specimens for confirmatory microscopy. Overall, incorporating AI analysis into routine laboratory workflow may reduce labor demands and shorten turnaround times by minimizing manual review of negative slides and unnecessary confirmatory microscopy on specimens unlikely to contain *Cyclospora*. However, because Techcyte AI and SOC do not achieve 100% agreement, it should be used as a screening aid to complement, rather than replace, laboratory scientist expertise in the definitive identification of *Cyclospora*.

A limitation of this study is that modified acid-fast staining at our site was performed only when requested by a physician or when *Cyclospora* was suspected based on wet mount examination. Consequently, some positive specimens may have been missed by SOC when oocysts were not initially detected or confirmatory staining was not requested. In cases where low organism burden may have contributed to missed detection by wet mount microscopy, it is possible that AI identified oocysts that were otherwise overlooked during routine examination.

Techcyte AI identification of *Cyclospora* using wet mount preparations has previously demonstrated to be successful (7, 10). Although those studies evaluated fewer positive specimens than the present study (10 and 3 versus 31), their findings raise the possibility that Techcyte AI may perform more accurately with wet mount preparations than trichrome-stained slides for detecting *Cyclospora*. However, unlike trichrome-stained slides, wet mount preparations must be imaged shortly after preparation to prevent desiccation. Ensuring timely scanning of wet mount slides during the increased demands of an outbreak may be challenging. Future studies could directly compare the performance of Techcyte AI in identifying *Cyclospora* and other ova and parasites in wet mount and trichrome-stained preparations of the same specimens. Such investigations could inform the optimal integration of AI-assisted analysis into routine parasitology workflows.

A challenge in *Cyclospora* detection is determining when to perform confirmatory microscopy. Some laboratories conduct *Cyclospora*-specific testing only when explicitly requested by the ordering physician. This approach has limitations, as physicians may be unaware that *Cyclospora* cannot be reliably identified through routine O&P examinations. Even when physicians recognize this limitation, they may not know which specific parasite to suspect, potentially leading to requests for *Cyclospora* testing with every O&P examination. Other laboratories, including the laboratory in this study, use a reflex testing approach in which confirmatory testing is performed when *Cyclospora* is suspected on routine preparations. However, the subjective decision to initiate additional testing may increase scientist workload by prompting confirmatory examinations of specimens that ultimately test negative. AI-assisted screening of routine trichrome-stained preparations could help standardize the identification of specimens warranting further evaluation, thereby supporting more targeted selection for confirmatory testing and potentially reducing unnecessary microscopy.

